# Pregnenolone sulfate, cannabidiol, minocycline, and L-serine differentially improve neuronal function in patient-derived cortical neurons carrying *GRIN2B* variants

**DOI:** 10.64898/2026.12.16.774095

**Authors:** Wote Amelo Rike, Omveer Sharma, Aviram Shemen, Ashwani Choudhary, Yara Hussein, Ritu Nayak, Ory Perlsman, Utkarsh Tripathi, Moshe Tzvi Rupp, Shani Stern

**Author notes:** corresponding author: Shani Stern,. Contributed equally (Wote Amelo Rike, Omveer Sharma).

## Abstract

Autism spectrum disorder (ASD) is genetically heterogeneous, and distinct variants within the same gene may produce different molecular and functional consequences. Pathogenic GRIN2B variants are associated with neurodevelopmental disorder involving developmental delay, intellectual disability, and autistic features, yet targeted treatment options remain limited. We differentiated induced pluripotent stem cells (iPSCs) from two individuals carrying heterozygous predicted loss-of-function GRIN2B variants, a nonsense variant in UOHi080 (c.223G>T, p.(Glu75*)) and a canonical splice-donor variant in UOHi081 (c.1654+1G>A), both diagnosed with ASD and intellectual disability, into cortical neurons and assessed their electrophysiological properties at two maturation stages. Both lines showed increased evoked action potential (AP) firing at the early stage relative to controls, followed by reduced firing and spontaneous excitatory postsynaptic current (EPSC) frequency at the later stage of differentiation. To identify patient-specific treatments, we assembled a panel of compounds already in human use that act as N-methyl-D-aspartate (NMDA) receptor co-agonists and modulators or target inflammatory, glial, and stress-related pathways implicated in ASD. We tested nine possible compounds per line (eleven total), with seven shared between lines, and used patient-derived neuronal electrophysiology as the primary screen. Based on that screen, we selected four compounds, L-serine, minocycline, pregnenolone sulfate, and cannabidiol, for transcriptomic profiling in treated and untreated neurons. Pregnenolone sulfate (PS) and cannabidiol (CBD) increased evoked firing in both lines, and minocycline increased firing in both lines, most strongly in UOHi081. The synaptic deficit responded differently by line: to L-serine in UOHi081 and to CBD combined with minocycline or L-serine in UOHi080. RNA sequencing analysis showed that UOHi080 had widespread reductions in glutamatergic and synaptic transcripts, whereas UOHi081 had reduced GRIN2B and increased GRIN2A expression. Nevertheless, 447 of the 649 genes differentially expressed in both lines were concordantly altered, with enrichment of synaptic, ion-channel, and cell-adhesion pathways. Across the four profiled treatments in both lines, 60–80% of disease-associated genes shifted towards control expression after the treatment, more than expected from expression-matched random sets (permutation P = 0.0001), with the largest shift after minocycline in UOHi080. Together, the electrophysiological and transcriptomic data identify PS, CBD, and minocycline as candidate interventions for late neuronal hypoexcitability, and L-serine or CBD combinations, including with minocycline, for line-specific synaptic deficits in GRIN2B-related disorders.

## Introduction

Autism spectrum disorder (ASD) is a highly heterogeneous neurodevelopmental condition characterized by persistent deficits in social communication and interaction, alongside restricted and repetitive patterns of behavior (1). ASD affects approximately 1 in 100 children worldwide (2), and nearly 70% of affected individuals have at least one co-occurring psychiatric disorder, contributing to substantial lifelong functional and socioeconomic burdens (3). Despite its prevalence and clinical impact, pharmacological treatment remains limited. Risperidone and aripiprazole, the two medications approved by the US Food and Drug Administration (FDA) specifically for ASD-associated symptoms, target irritability rather than the core features of the condition (4–6). No approved pharmacological treatment directly addresses the underlying neurobiological mechanisms of ASD. This therapeutic gap underscores the need for mechanism-based interventions tailored to biologically and genetically defined subgroups.

Several studies, including analyses of twins and families, consistently highlight the significant influence of genetics in ASD onset, identifying hundreds of candidate loci associated with the disorder (7–13). Although estimates vary across studies, genetics consistently accounts for a substantial proportion of ASD risk within populations, typically ranging from approximately 80% (9, 14). Among the numerous risk genes is the GRIN2 family (15, 16), where *GRIN2B* has emerged as a high-confidence contributor to ASD and related neurodevelopmental disorders (17). *GRIN2B* encodes the GluN2B subunit of the N-methyl-D-aspartate receptor (NMDAR), a glutamate-gated ion channel critically involved in synaptic plasticity, neuronal maturation, and activity-dependent circuit refinement (18, 19). Advances in genome sequencing have identified several hundred *GRIN2B* variants (20–23). These fall into different functional classes, including nonsense, frameshift, and canonical splice-site changes, which reduce the number of functional receptors through haploinsufficiency, and missense variants, which may either reduce or increase receptor function (24). Most individuals with *GRIN2B*-related neurodevelopmental disorder present with intellectual disability and developmental delay, with motor impairment, ASD, and epilepsy (25). Such disruptions are expected to cascade through synaptic signaling and neuronal communication, potentially contributing to the core symptoms and cognitive impairments observed in these patients (26, 27).

The precise mechanisms by which several pathogenic de novo *GRIN2B* variants cause clinical symptoms remain unclear (28), partly because homozygous *GRIN2B*-null mice die perinatally (29). Evidence has come instead from other systems, where *GRIN2B* disruption impairs neuronal differentiation in humans (30) and induces social deficits in zebrafish (16). Further evidence comes from a mouse model carrying the patient-associated GluN2B(L825V) variant, which exhibited reduced GluN2B contribution to synaptic NMDA receptor currents alongside cognitive and behavioural abnormalities (31). A shared trend of early maturation and hyperexcitability across diverse ASD-related mutations has been reported as a possible cause for deterioration of synaptic connections and cell death in iPSC-derived cortical neurons (32). The link between excitotoxicity and ASD is further supported by the higher prevalence of epilepsy in individuals with ASD compared to the general population (33–35).

Altered neuronal excitability may also affect the neural circuits involved in social behaviour. Comparative studies across species have identified conserved circuits governing social behaviour, where functional differences arise from altered activity within overlapping cortical and subcortical structures (36, 37). Multiple neurotransmitters and neuromodulators coordinate these circuits, and variation in their levels, release, or receptor density can alter behavioural output (37). The excitation/inhibition (E/I) imbalance hypothesis holds that a shift in the relative strength of excitatory and inhibitory signalling is a common feature of neuropsychiatric disorders, including ASD (38, 39). Alterations in glutamatergic and GABAergic signalling have been reported in ASD, including differences in plasma glutamate and GABA levels (40, 41) and in the differential expression of synaptic and connectivity genes (42, 43). *In vivo*, disruption of E/I balance in the medial prefrontal cortex produces marked cognitive and behavioural abnormalities, particularly social dysfunction (38), making cortical neurons the target of the differentiation protocol used here. Given the central role of NMDARs in excitatory transmission, *GRIN2B* variants may represent a biologically coherent and therapeutically tractable pathway within the broader genetic landscape of ASD.

In GRIN-related disorders, treatment is increasingly guided by the functional consequence of the variant. Preclinical evidence also supports the importance of treatment timing, as early administration of D-cycloserine restored NMDA receptor currents and long-term depression and improved later behavioural abnormalities in mice carrying the GluN2B(C456Y) variant (44). Receptor blockade has been investigated for gain-of-function variants, with benefit reported in a randomised placebo-controlled trial and a cohort stratified by variant class (45, 46). For loss-of-function variants, a retrospective series and a non-randomised phase 2A study have reported clinical improvement associated with L-serine, a precursor of the NMDA receptor co-agonist D-serine (47, 48). Both lines studied here carry predicted loss-of-function variants, a nonsense variant in UOHi080 and a canonical splice donor variant in UOHi081, placing them in the group for which co-agonist supplementation is the established rationale. Building on this rationale, we selected compounds targeting glutamatergic signalling and synaptic plasticity alongside other biological processes implicated in ASD-associated neuronal dysfunction. D-serine acts as an NMDA receptor co-agonist at the glycine-binding site (49), while L-serine contributes to co-agonist availability through serine metabolism (50). Magnesium L-threonate (MgT) was included for its reported ability to increase brain magnesium levels (51). Pregnenolone sulfate (PS) was selected for its positive allosteric modulation of GluN2A- and GluN2B-containing NMDA receptors and its reported ability to restore receptor currents in neurons expressing loss-of-function *GRIN2B* variants (52).

Beyond glutamatergic modulation, the pharmacological panel included compounds with reported effects on inflammatory, glial, and cellular stress pathways, as well as agents with broader neuromodulatory actions. Among these, minocycline and luteolin have been investigated in ASD and fragile X syndrome, although findings remain mixed or preliminary (53–55). Other candidates included the cyclooxygenase inhibitor nabumetone (56) and the angiotensin II type 1 receptor antagonist losartan potassium (LP) (57, 58). Cannabidiol (CBD) was selected for its neuromodulatory and anti-inflammatory actions, with a proof-of-concept randomised trial reporting improvements in disruptive behaviour in ASD (59). Two additional combinations, CBD with minocycline and CBD with L-serine, were selected based on preliminary responses to individual compounds in these neuronal lines. Although clinical evidence for most candidates remains limited, evaluating these compounds in patient-derived cortical neurons under standardized conditions allows us to assess mutation-dependent electrophysiological responses and their association with transcriptional changes.

Various experimental paradigms have been employed to examine the electrophysiological responses of neurons with mutant GluN2B (28, 60–62). Translating those findings has been limited by the scarcity of human models carrying the patient’s own variant in the patient’s own genetic background. Patient-derived induced pluripotent stem cells (iPSCs) retain that background and can be differentiated into functional neurons, allowing cellular phenotypes to be measured directly in the patient’s own genotype (63–67). The utility of these models is further supported by studies identifying disease-associated abnormalities, including protein aggregation in iPSC-derived neurons carrying NGLY1 mutations (68). Similarly, human neural organoids carrying WWOX mutations have revealed abnormalities in neuronal differentiation and excitability, with gene restoration improving neuronal function (69). They also allow candidate compounds to be tested in parallel in the same cells, so that responses can be compared between individuals rather than inferred across studies.

Beyond identifying disease-associated cellular abnormalities, experimental models of monogenic neurodevelopmental disorders have also supported the development of targeted therapeutic strategies, including neuronal WWOX gene replacement, which improved neurological phenotypes in WWOX-deficient mice (70). In the present study, we generated iPSC-derived neurons from two individuals carrying *GRIN2B* variants and from healthy controls, unrelated, and characterized line-specific alterations in neuronal maturation and synaptic transmission. Recordings were made at two stages of maturation, week five (early stage) and week nine (late stage) after the start of differentiation. The neurons were characterized through whole-cell patch-clamp, immunocytochemistry, and RNA-seq. We then applied the selected drugs to evaluate whether they rescue neuronal deficits.

## Materials and Methods

### Ethical considerations

This study was approved by the Human Subjects Committee of the University of Haifa (protocol 223/23), and written informed consent was obtained from the participants’ legal guardians. Samples were obtained from individuals carrying *GRIN2B* variants and from healthy control donors, listed in Table 1. All experiments were conducted in accordance with the Declaration of Helsinki and the regulations of the Israeli Ministry of Health.

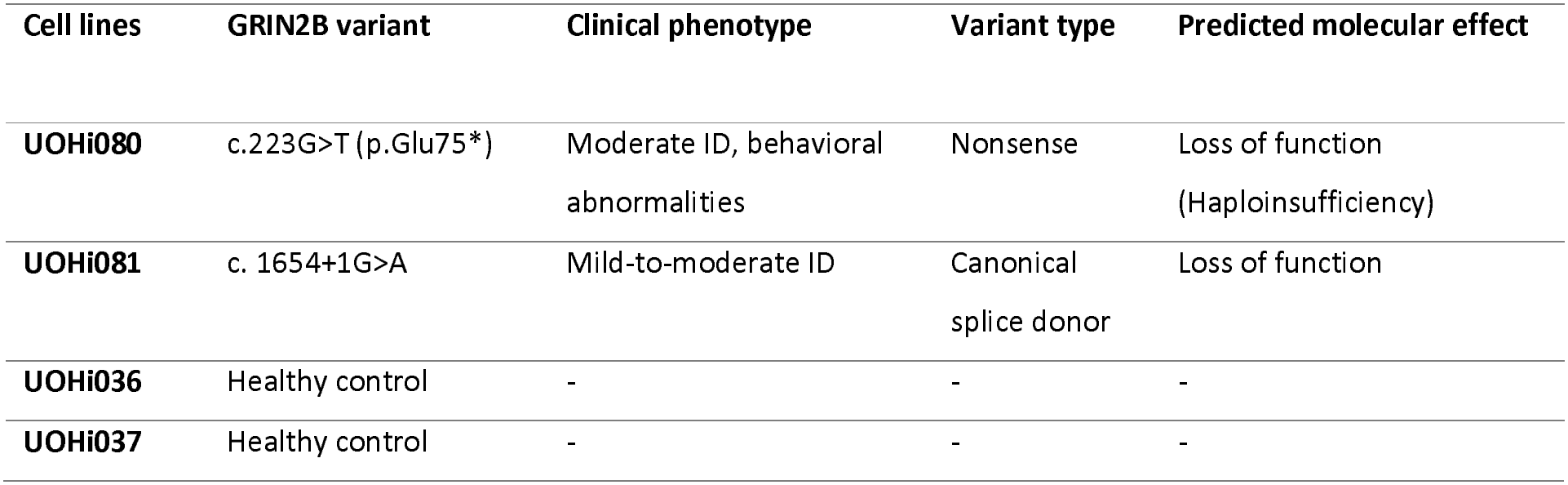
Clinical and genetic characteristics of patient-derived and control iPSC lines.

| **Cell lines** | **GRIN2B variant** | **Clinical phenotype** | **Variant type** | **Predicted molecular effect** |
|---|---|---|---|---|
| **UOHi080** | c.223G>T (p.Glu75*) | Moderate ID, behavioral abnormalities | Nonsense | Loss of function (Haploinsufficiency) |
| **UOHi081** | c. 1654+1G>A | Mild-to-moderate ID | Canonical splice donor | Loss of function |
| **UOHi036** | Healthy control | - | - | - |
| **UOHi037** | Healthy control | - | - | - |

### Immortalization of donor cells and iPSC generation

Peripheral blood mononuclear cells (PBMCs) obtained from donors were immortalized to establish lymphoblastoid cell lines (LCLs). Reprogramming was performed using non-integrating episomal vectors delivered with the Neon Transfection System (Invitrogen) (32). Briefly, approximately 1.3 × 10⁶ cells per line were electroporated using three 10-ms pulses at 1,650 V. Transfected cells were seeded onto Matrigel-coated plates in LCL medium supplemented with ROCK inhibitor, Y-27632 (StemCell Technologies, 72308). From days 2–4, cultures were maintained in ReproTeSR medium supplemented with fibroblast growth factor 2 (FGF2; 100 ng/mL). Transforming growth factor β1 (TGF-β1; 600 pg/mL) was added from day 5. Emerging iPSC colonies were manually isolated approximately 21–29 days after transfection and expanded on Matrigel-coated plates. Established iPSCs were maintained in mTeSR PLUS medium (100-0276, STEMCELL Technologies, Canada) in 6-well plates. Cells were passaged at 70–80% confluency using Gentle Cell Dissociation Reagent (100-0480, STEMCELL Technologies).

### Generating neuronal cultures from iPSCs

Two iPSC lines derived from individuals with ASD carrying *GRIN2B* variants, UOHi080 and UOHi081, and two healthy control lines were used. All cell lines were maintained below passage 50 and tested negative for mycoplasma. Cortical neurons were generated following a previously established protocol (32, 71). Briefly, iPSCs at approximately 80% confluency were dissociated mechanically with dispase (StemCell Technologies, 07923) to form embryoid bodies (EBs), which were transferred to low-adherence plates in mTeSR PLUS containing a ROCK inhibitor for 24 hours, followed by a further 24 hours in mTeSR PLUS alone. EBs were then maintained for 10 days in EB medium comprising DMEM/F12 with GlutaMAX (1:100), B27 supplement with retinoic acid (RA; 1:100), N2 supplement (1:100), and 0.1 µM LDN (Stemgent, 04-0074-02). EBs were subsequently plated onto poly-L-ornithine/laminin-coated plates and cultured for seven days in DMEM/F12 supplemented with N2, B27, and laminin. Rosettes of appropriate morphology were selected manually, dissociated with Accutase (StemCell Technologies, AT-104) and replated onto poly-L-ornithine/laminin-coated six-well plates in complete neural progenitor cell (NPC) medium containing DMEM/F12 with GlutaMAX (1:100), B27 with RA (1:100), N2 (1:100), laminin (1 µg/ml) and 20 ng/ml FGF2 (Joint Protein Central, Incheon, South Korea). After two passages and on reaching full confluency, NPCs were differentiated into cortical neurons in primary differentiation medium containing DMEM/F12, 1% N2, 2% B27, 2 mM GlutaMAX, 200 pM L-ascorbic acid (Sigma-Aldrich, A8960), 500 µg/ml dibutyryl-cAMP (Tocris, 1141), 1 µg/ml laminin (Invitrogen, A256075), 20 ng/ml BDNF (PeproTech, 450-02-500UG) and 20 ng/ml GDNF (PeproTech, 450-10-1MG), for 10 days. On day 11, cells were dissociated with Accutase, replated onto poly-L-ornithine/laminin-coated 48-well plates, and maintained in BrainPhys (StemCell Technologies, 05790) supplemented with the same components at the same concentrations as the primary differentiation medium.

### Pharmacological screening

Cortical neurons from each ASD line were assigned to separate treatment groups. Seven groups were common to both lines and comprised D-serine (2 µM), L-serine (0.5 mM), PS (100 µM), minocycline hydrochloride (2 µM), CBD (1 µM), CBD with minocycline, and CBD with L-serine. Two further groups were specific to UOHi080: nabumetone (1 µM) and luteolin (1.25 µM), and two to UOHi081: losartan potassium (LP) (2.5 µM) and MgT 200 µMTreatment was started on the first day of differentiation and supplied when feeding the neurons.

### Electrophysiological recordings

Whole-cell patch-clamp recordings were performed on cortical neurons from each ASD line and from the unaffected control lines at two stages of maturation, 5 weeks and 9 weeks after the onset of differentiation, following previously described methods. The same recording protocol was subsequently applied following differentiation with each treatment. Culture coverslips were placed in a recording chamber filled with HEPES-based artificial cerebrospinal fluid (ACSF) containing (in mM): 10 mM HEPES (H0887, Sigma-Aldrich), 139 mM NaCl (S9888, Sigma-Aldrich), 4 mM KCl (P3911, Sigma-Aldrich), 2 mM CaCl2 (223506, Sigma-Aldrich), 10 mM D-glucose (G7021, Sigma-Aldrich), and 1 mM MgCl2 (7791-18-6, Merck), at pH 7.4 and osmolarity was adjusted to 305-310 mOsm/L. Recording micropipettes with a tip resistance ranging from 9 to 12 MΩ, were filled with an internal solution containing K-130 mM K-gluconate (G4500, Sigma-Aldrich), 6 mM KCl, 4 mM NaCl, 10 mM Na-HEPES (H3784, Sigma-Aldrich), 0.2 mM EGTA (03777, Sigma-Aldrich), 0.3 mM GTP (51120, Sigma-Aldrich), 2 mM Mg-ATP (A9187, Sigma-Aldrich), 0.2 mM cAMP, and 10 mM D-glucose. All recordings were conducted at room temperature using Clampex v11.1 with a sampling rate of 20 kHz.

Evoked action potentials (APs) were recorded in current-clamp mode at a steady membrane potential of −60 mV, maintained by a constant holding current. Depolarising current was injected in 38 incremental steps of 3 pA and 400 ms duration, beginning 12 pA below the holding current. Total evoked APs were defined as the number of APs fired across all 38 depolarising steps, and maximum evoked APs as the greatest number fired at any single step. Spontaneous excitatory postsynaptic currents (EPSCs) were recorded in voltage-clamp mode with neurons held at −60 mV. For each cell, we calculated event frequency as the number of detected events divided by the recording duration and computed the mean amplitude across all detected events.

### Immunocytochemistry

Following the experimental procedures, the cells were fixed in a 4% paraformaldehyde solution for 15 minutes. Subsequently, the fixed cells were subjected to three washes with DPBS, followed by blocking and permeabilization using a solution of PBS containing 0.1-0.2% Triton X-100 and 10% horse serum. The coverslips were then incubated overnight at 4°C with the primary antibodies: mouse anti-Nestin (CST, #33475, 1:500) and rabbit anti-PAX6 (CST, #60433, 1:250) for NPCs, and chicken anti-MAP2 (Abcam, ab92434, 1:500) and rabbit anti-TBR1 (Abcam, ab183032, 1:250) for neurons in the blocking solution. The following day, we washed the coverslips with DPBS and incubated them with DAPI (Abcam, ab228549, 1:2500) and the corresponding secondary antibodies: Goat anti-mouse IgG H&L (Alexa Fluor 488) (Abcam, ab150117, 1:250), goat anti-rabbit IgG H&L (Alexa Fluor 594) (Abcam, ab150084, 1:250), goat anti-Rabbit IgG H&L (Alexa Fluor 488) (Abcam, ab150081, 1:250), and goat anti-chicken IgY H&L (Alexa Fluor 568) (Abcam, ab175711, 1:250). After three additional washes, the coverslips were mounted on glass slides using Fluromount-G (Thermo Fisher Scientific) as the mounting medium and allowed to dry overnight, protected from light. The next day, fluorescence signals were visualized using a Leica THUNDER imager.

### RNA extraction and sequencing

Total RNA was extracted from iPSC-derived cortical neurons at week 9 of differentiation, derived from two patient lines carrying *GRIN2B* variants and two healthy control lines, using TRIzol (Invitrogen, 15596026). For each patient line, untreated cultures and cultures treated with L-serine, minocycline, PS, or cannabidiol were collected, together with untreated cultures from each control line. The isolated aqueous phase was mixed with 100% ethanol at a 1:1 ratio and purified using the Zymo RNA Clean & Concentrator kit according to the manufacturer’s instructions (Zymo Research, R1017), including on-column DNase I digestion. RNA was eluted in 40 µl RNase-free water. Two libraries were prepared from each condition from a single differentiation, giving 24 libraries in total.

RNA quality control, library preparation, and sequencing were performed by Macrogen Europe (Amsterdam, the Netherlands). Libraries were prepared from poly(A)-selected mRNA using the Illumina TruSeq Stranded mRNA LT Sample Prep Kit and sequenced on an Illumina NovaSeq X Plus in paired-end mode (2 × 151 bp), with a target depth of 40 million reads per sample. Samples yielded 32.6–66.3 million reads (mean 46.0 million), with Q30 of 95.7–95.9%, Q20 of 99.0–99.1%, and GC content of 50.1–51.8%. Sequencing reads were processed on the Galaxy Europe server (usegalaxy.eu). Read quality was assessed with FastQC, and adapters and low-quality reads were removed with Cutadapt (v5.2). Trimmed reads were aligned to the human reference genome GRCh38/hg38 using STAR (v2.7.11b). Gene-level counts were generated with featureCounts (Subread v2.1.1), assigning reads to exons and summarising at the gene level using the built-in hg38 annotation. All 24 samples were retained for downstream analysis.

Differential expression was analysed with DESeq2 (v1.40.2; Galaxy wrapper v2.11.40.8+galaxy2), which fits a negative binomial generalised linear model with median-of-ratios size-factor normalisation. Significance was assessed by the Wald test, and *P* values were adjusted for multiple testing by the Benjamini–Hochberg procedure. Each patient line was compared with the pooled control lines, and within each line, each treatment was compared with the untreated condition. Genes with an adjusted P-value (FDR) < 0.05 and |log₂ fold change| > 0.58 were considered differentially expressed. Functional enrichment of differentially expressed genes (DEGs) was assessed with DAVID, using Gene Ontology and UniProt keyword categories and KEGG pathways against the default human background.

### Statistical analysis

Electrophysiological recordings were analysed with custom-written MATLAB scripts following previously described procedures (72). Group values are reported as medians with 25th and 75th percentiles. Because the data were not normally distributed, non-parametric tests were used throughout. Differences across all conditions within a line were assessed by the Kruskal–Wallis test, followed by pairwise comparison of each treatment with the untreated condition of the same line and with the control condition, using the two-sided two-sample Kolmogorov–Smirnov test. P values from the treatment comparisons were corrected by the Holm–Bonferroni method within each panel across the treatment arms. The comparison between untreated neurons and control neurons, which defines the phenotype rather than a treatment effect, is reported without correction. Cells were treated as the unit of analysis and significance was set at P < 0.05. A treatment was considered to have restored the measured parameter towards control levels when the treated group differed significantly from the untreated patient group (Holm-corrected P < 0.05). Figures were generated using R (version 4.3.2).

. Figures were generated using R (version 4.3.2).

### Concordance analysis

to assess agreement between the two patient lines, the genes differentially expressed in each line relative to the pooled control lines were intersected. Genes reaching significance in both lines were classified as concordant when their log₂FC values shared the same sign and discordant when the signs differed. Genome-wide agreement was assessed by Spearman rank correlation of log₂FC values across all genes tested in both contrasts, irrespective of significance. Concordantly changed genes were ranked by the mean absolute log₂FC across the two lines, and the ten highest-ranked upregulated and ten highest-ranked downregulated genes were displayed as a heatmap of log₂FC values.

### Directional reversal analysis

to determine whether treatment shifted the disease-associated transcriptome towards the control state, disease and treatment fold changes were compared gene by gene in R (version 4.3.2). Disease fold changes were taken from the untreated-versus-control contrast and treatment fold changes from the treated-versus-untreated contrast of the same line, and the orientation of each was verified against the ratio of the underlying count columns by Spearman correlation. Genes with a mean count below 10 were excluded. A disease gene was scored as reversed when its treatment log₂FC was opposite in sign to its disease log₂FC. The observed proportion of reversed genes was compared with 10,000 random gene sets matched to the disease genes in size and expression level, drawn across ten count bins from the genes tested in the same comparison (random seed 42). Empirical P values were calculated as (k + 1)/(n + 1), where n is the number of permutations (10,000), and k is the number of random sets whose proportion reached or exceeded the observed proportion. The test is one-sided, and the minimum attainable value is 1/10,001, reported as P < 0.0001.

## Results

### Cortical neurons derived from control and patient iPSC lines express key markers

Cortical neurons were generated from two patient-derived iPSC lines carrying predicted loss-of-function *GRIN2B* variants (UOHi080 and UOHi081) and healthy control lines through sequential embryoid body formation, neural rosette formation, and neural progenitor differentiation (Fig. 1a(i) shows the schematics of the differentiation protocol). Drug treatment was initiated at the onset of primary differentiation and continued until the designated analysis time points at weeks 5 and 9. Whole-cell patch-clamp recordings were performed at both time points, whereas immunocytochemistry and RNA sequencing were conducted at week 9 (Fig. 1a(ii)).

**Figure 1.**
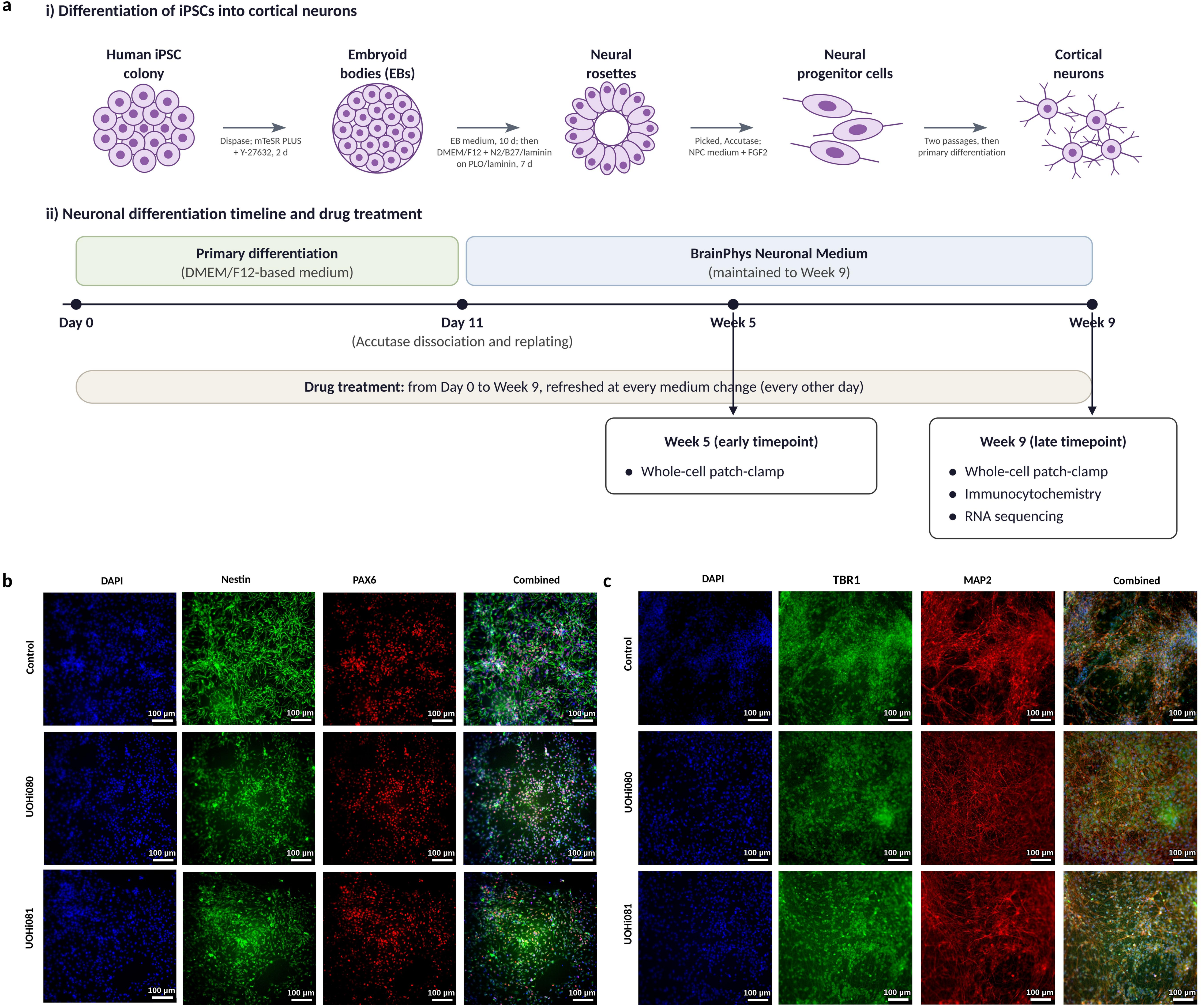
Key NPC and cortical neuronal markers are expressed similarly in GRIN2B patients and healthy control-derived neurons. a. Experimental design. i) Cortical neurons were derived from two ASD iPSC lines carrying *GRIN2B* variants (UOHi080, UOHi081) and two control lines through embryoid body and neural rosette formation. ii) Treatment and analysis schedule. Day 0 denotes the onset of primary differentiation. Neurons were replated into BrainPhys medium on day 11 and treated from day 0 to week 9, with proteins and growth factors refreshed at every medium change. Whole-cell patch-clamp recordings were made at weeks 5 and 9, and immunocytochemistry and RNA sequencing were performed at week 9. B. Neural progenitor cells immunostained for Nestin and PAX6. C. Cortical neurons immunostained for TBR1 and MAP2. Nuclei were counterstained with DAPI. Scale bars: 100 μm.

To assess differentiation, untreated cultures were examined for stage-specific neural markers. At the progenitor stage, cells from the control and both patient-derived lines expressed the neural progenitor markers Nestin and PAX6 (Fig. 1b). At week 9, cultures from all three groups contained MAP2-positive neurons expressing the deep-layer cortical marker TBR1 (Fig. 1c). These findings confirmed the presence of neural progenitors and cortical neurons across the control and patient-derived cultures.

### GRIN2B mutant neurons are hyperexcitable early in maturation, and their responses to treatment depend on the line

To assess the intrinsic excitability of *GRIN2B* mutant neurons, we recorded AP firing evoked by depolarizing current steps in whole-cell current clamp. We quantified the total number of APs and the maximal number of APs elicited by a single current step. Neurons from two *GRIN2B* mutant neurons were recorded and compared with control neurons, as shown in the representative traces (Fig. 2a, b). At the early stage of differentiation, neurons from both *GRIN2B* mutant neurons fired more APs than control neurons. The median number of total evoked APs was 38.0 (IQR 28.5–47.2) in control neurons, compared with 58.5 (44.0–70.7) in UOHi080 neurons (*P* = 7.3 × 10⁻¹⁰) and 45.0 (36.6–55.9) in UOHi081 neurons (*P* = 5.3 × 10⁻⁴) (Fig. 2c, d). Similarly, the maximum number of APs fired in a single step was higher in UOHi080 (median 3.0, IQR 2.0–3.6; *P* = 8.7 × 10⁻⁶) and UOHi081 neurons (3.0, 3.0–3.6; *P* = 2.6 × 10⁻¹⁰) than in control neurons (2.0, 2.0–3.0) (Fig. 2e, f). These results show increased intrinsic excitability in both *GRIN2B*-mutant neuronal lines at the early stage of differentiation.

**Figure 2.**
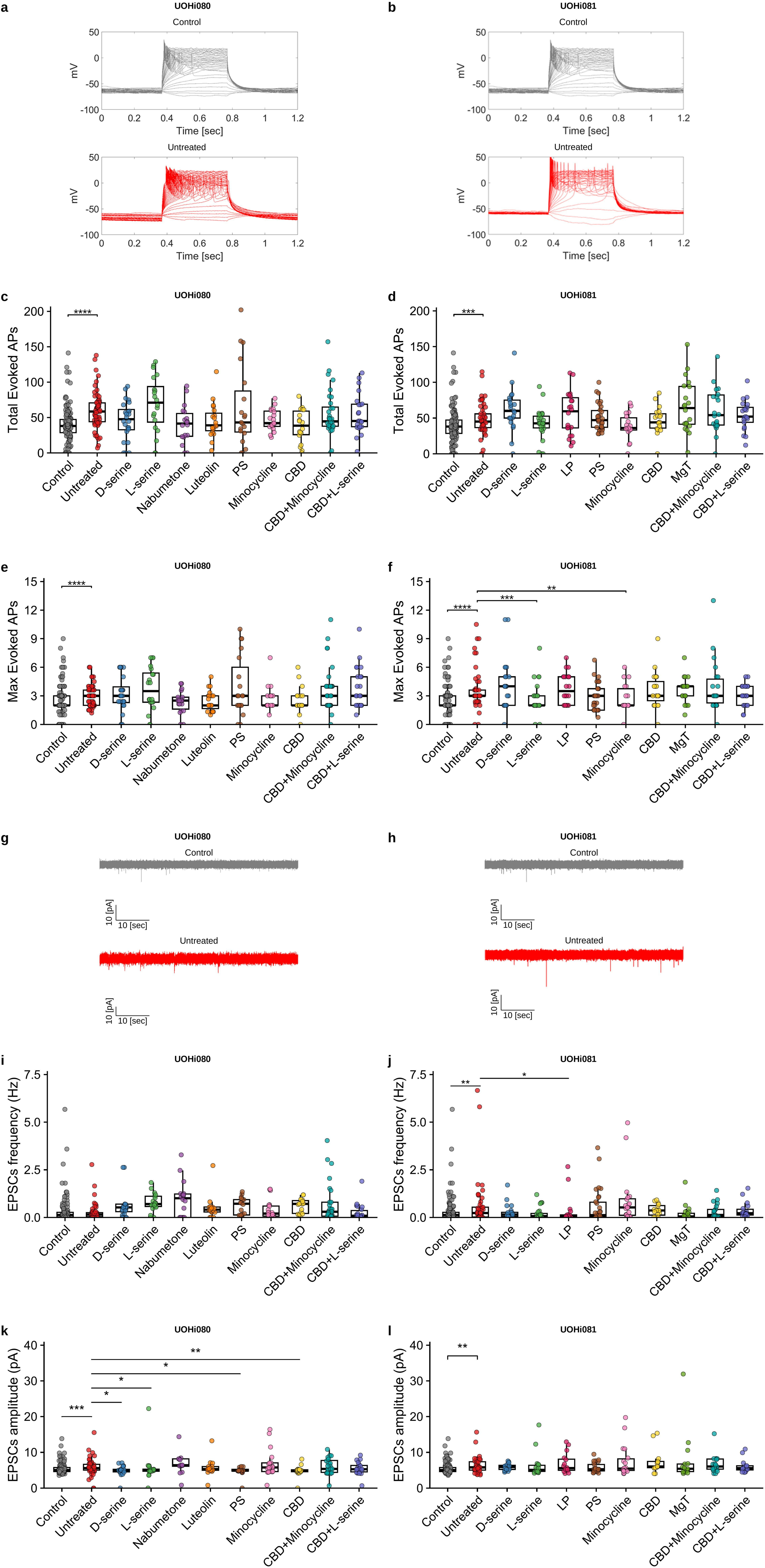
Early hyperexcitability and treatment response in GRIN2B patient-derived neurons. Current-clamp and voltage-clamp recordings of control and GRIN2B patient neurons (UOHi080 and UOHi081) with and without treatment were recorded. Evoked action potentials: Representative whole-cell current-clamp recordings of APs evoked by 38 depolarising current steps (3 pA increments, 400 ms) in control neurons (grey) and untreated patient neurons (red), at a membrane potential of −60 mV. (a) UOHi080 (red) and control(grey). (b) UOHi081 (red) and control (grey). The total number of APs across all current steps is higher in untreated patient neurons compared to controls in (c) UOHi080 and (d) UOHi081. Similarly, the mean maximum number of evoked APs fired in a single current step is higher in untreated patient neurons compared to healthy controls in (e) UOHi080 and (f) UOHi081. Spontaneous synaptic activity: Whole-cell voltage-clamp recordings of spontaneous EPSCs at a holding potential of −60 mV. Representative EPSC traces from control and untreated neurons: (g) UOHi080 (red) and control (grey) neurons, and (h) UOHi081 (red) and control (grey) neurons. The median EPSC frequency in untreated UOHi081 neurons: (i) UOHi080 and (j) UOHi081 compared to healthy controls. The EPSC frequency in UOHi081 was higher than in healthy controls. EPSC amplitude was larger in untreated neurons from both lines: (k) UOHi080 compared to controls and (l) UOHi081 compared to controls. The number of neurons per group was 116–139 control

To determine whether these changes in intrinsic excitability were accompanied by alterations in excitatory synaptic transmission, we recorded excitatory postsynaptic currents (EPSCs) using whole-cell voltage-clamp recordings (Fig. 2g–l). Neurons from both ASD lines showed larger EPSC amplitudes than control neurons (median 5.6 pA, IQR 5.1–6.7, in UOHi080 and 5.8 pA, 5.0–7.4, in UOHi081, versus 5.1 pA, 4.6–5.8, in controls; *P* = 1.3 × 10⁻⁴ and *P* = 0.0037, respectively; Fig. 2k, l). However, the two lines differed in EPSC frequency. In UOHi081, increased intrinsic excitability was accompanied by higher EPSC frequency (median 0.23 Hz, IQR 0.02–0.54, versus 0.13 Hz, 0.02–0.27, in controls; *P* = 0.0042; Fig. 2j), whereas UOHi080 did not differ from controls (0.15 Hz, 0.04–0.25; *P* = 0.15; Fig. 2i).

We next evaluated whether pharmacological treatments modified these electrophysiological abnormalities. At this early stage of differentiation, none of the treatments significantly altered total or maximal AP firing in UOHi080 (Fig. 2c, e). In UOHi081, total AP firing was similarly unaffected (Fig. 2d). However, two treatments reduced maximum AP firing compared with untreated neurons (median 3.0, IQR 3.0–3.6): L-serine (2.0, 2.0–3.0; P = 6.1 × 10⁻⁴) and minocycline (2.0, 2.0–3.8; P = 0.0049) (Fig. 2f). Treatment effects on EPSC properties were more pronounced but differed between the two lines. In UOHi080, four treatments reduced EPSC amplitude compared with untreated neurons (median 5.6 pA, IQR 5.1–6.7): CBD (4.9 pA, 4.6–5.1; P = 0.0012), D-serine (5.0 pA, 4.8–5.5; P = 0.013), PS (4.9 pA, 4.8–5.3; P = 0.015) and L-serine (5.0 pA, 4.8–5.4; P = 0.019) (Fig. 2k).

In this line and at this early time point GRIN2B mutant neurons did not exhibit EPSC frequency alterations (Fig. 2i). In UOHi081 that had increased EPSC frequency compared to controls, LP reduced EPSC frequency (median 0.05 Hz, IQR 0.00–0.13, versus 0.23 Hz, 0.02–0.54, in untreated neurons; P = 0.021; Fig. 2j), but no treatment significantly reduced EPSC amplitude (Fig. 2l).

### *GRIN2B* mutant neurons become hypoexcitable later in maturation with reduced synaptic activity, and L-serine, CBD, and minocycline differentially rescue these phenotypes

We next examined whether the electrophysiological alterations observed at the early differentiation stage persisted as cortical neurons matured and whether their responses to pharmacological treatments changed over time. Whole-cell patch-clamp recordings at the late differentiation stage revealed a reduction in the excitability of *GRIN2B* mutant neurons compared to controls (Fig. 3a-f). The median number of total evoked APs was 54.0 (IQR 41.8–74.2) in control neurons, compared with 38.0 (21.9–51.3) in UOHi080 neurons (*P* = 6.9 × 10⁻⁵) and 37.0 (9.6–47.4) in UOHi081 neurons (*P* = 4.3 × 10⁻⁴) (Fig. 3a–d). Maximum firing was also reduced in both lines: 2.0 (1.7–2.7) in UOHi080 (*P* = 5.9 × 10⁻⁷) and 2.0 (1.6–3.0) in UOHi081 (*P* = 0.0044), compared with 3.0 (2.0–4.0) in controls (Fig. 3e, f). Excitatory synaptic transmission was also impaired, with reduced EPSC frequency in both lines.

**Figure 3.**
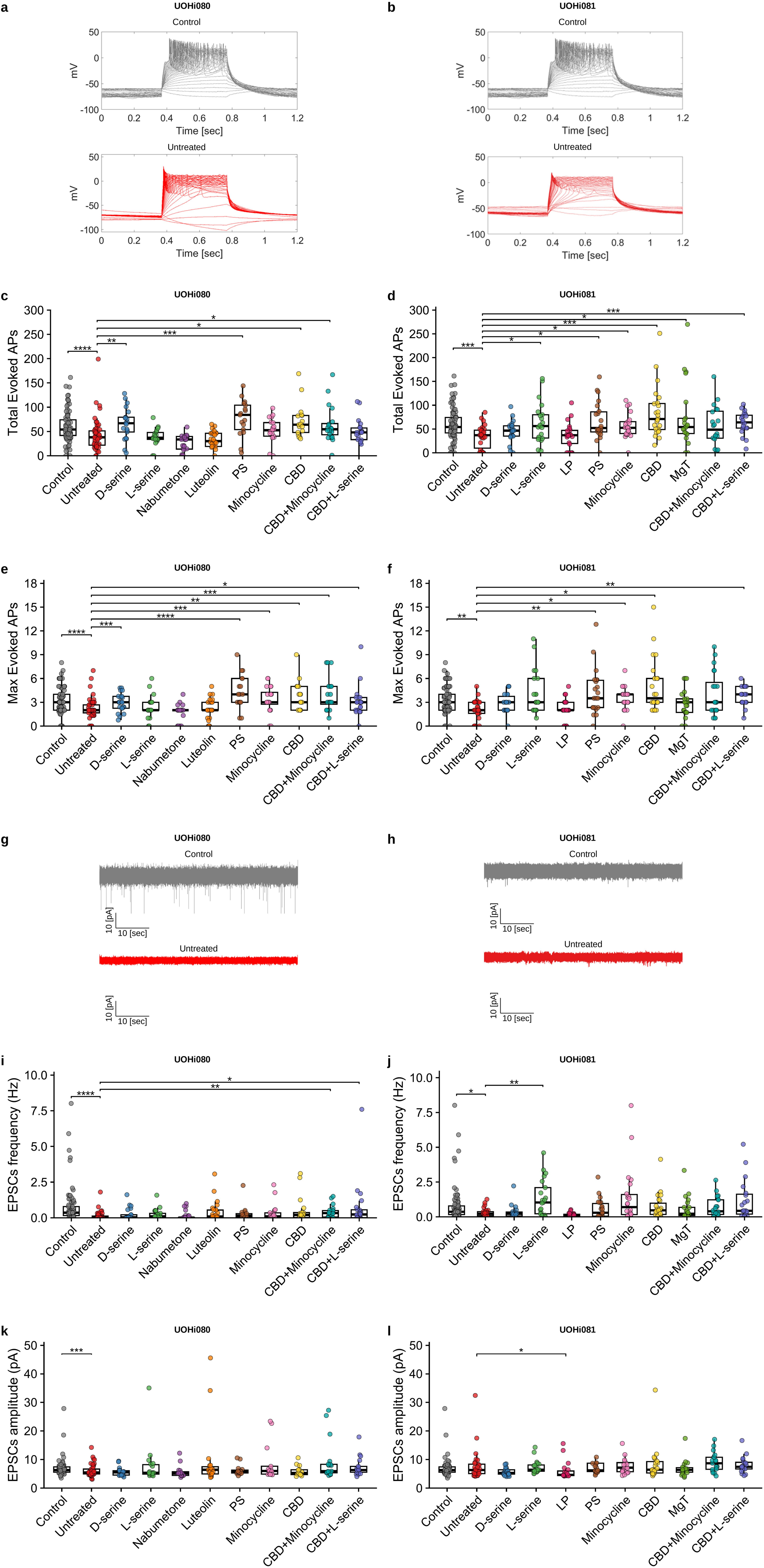
Late hypoexcitability and synaptic deficits in *GRIN2B* patient-derived neurons, with firing increased by PS and CBD. Current-clamp and voltage-clamp recordings of control and GRIN2B patient neurons (UOHi080 and UOHi081) with and without treatment were recorded. Evoked action potentials: Representative whole-cell current-clamp recordings of APs evoked by 38 depolarising current steps (3 pA increments, 400 ms) in control neurons (grey) and untreated patient neurons (red), at a membrane potential of −60 mV. (a) UOHi080 (red) and control (grey). (b) UOHi081(red) and control (grey). The total number of APs across all current steps, showing fewer APs in untreated patient neurons than in controls, and an increase with several treatments. (c) UOHi080. (d) UOHi081. Similarly, the maximum evoked APs fired in a single current step show the same pattern. (e) UOHi080. (f) UOHi081. Spontaneous synaptic activity: Whole-cell voltage-clamp recordings of spontaneous EPSCs at a holding potential of −60 mV. Representative EPSC traces from control and untreated neurons. (g) UOHi080 (red) and control (grey) neurons, and (h) UOHi081 (red) and control (grey) neurons. The median EPSC frequency is lower in untreated neurons from both lines. (i) UOHi080. (j) UOHi081. EPSC amplitude, showing a smaller amplitude in untreated UOHi080 neurons. (k) UOHi080. (l) UOHi081. Number of neurons per group (n): 73–82 control

Median EPSC frequency was 0.04 Hz (IQR 0.00–0.13) in UOHi080 (*P* = 5.4 × 10⁻¹¹) and 0.22 Hz (0.08– 0.37) in UOHi081 (*P* = 0.015), compared with 0.36 Hz (0.16–0.78) in controls (Fig. 3g–j). In UOHi080, median EPSC amplitude was lower than in controls (5.5 pA, IQR 4.9–6.7, versus 6.3 pA, 5.5–7.4; *P* = 3.5 × 10⁻⁴; Fig. 3k), whereas the amplitude in UOHi081 did not differ significantly from controls (6.3 pA, 5.0–8.4; *P* = 0.31; Fig. 3l). Thus, at late stage of differentiation, both lines with GRIN2B variants showed reduced intrinsic excitability and synaptic activity, with the more severe synaptic deficit in UOHi080.

Several treatments significantly increased AP firing in these hypoexcitable neurons. In UOHi080, the median number of total evoked APs increased from 38.0 (IQR 21.9–51.3) in untreated neurons to 67.0 (49.0–79.2) with D-serine (*P* = 0.0036), 84.0 (54.0–104.0) with PS (*P* = 6.4 × 10⁻⁴), 64.0 (48.0–83.0) with CBD (*P* = 0.014) and 54.5 (43.2–66.2) with CBD + minocycline (*P* = 0.024), whereas the other treatments had no significant effect (Fig. 3c). Maximum firing also increased, from 2.0 (1.7– 2.7) in untreated UOHi080 neurons to 3.0 (2.2–3.8) with D-serine (*P* = 8.3 × 10⁻⁴), 4.0 (3.0–6.0) with PS (*P* = 2.7 × 10⁻⁵), 3.0 (2.8–4.2) with minocycline (*P* = 8.3 × 10⁻⁴), 3.0 (2.0–5.0) with CBD (*P* = 0.0047), 3.0 (2.8–5.0) with CBD + minocycline (*P* = 8.3 × 10⁻⁴) and 3.0 (2.0–3.6) with CBD + L-serine (*P* = 0.018) (Fig. 3e). D-serine, PS, CBD, and CBD + minocycline increased both measures of AP firing, whereas minocycline and CBD + L-serine affected maximal firing alone.

In UOHi081, the median number of total evoked APs increased from 37.0 (IQR 9.6–47.4) in untreated neurons to 56.0 (31.0–80.0) with L-serine (*P* = 0.025), 52.0 (43.9–85.9) with PS (P = 0.019), 52.5 (40.5–65.2) with minocycline (*P* = 0.029), 71.0 (49.0–103.5) with CBD (*P* = 4.8 × 10⁻⁴), 54.0 (40.5–72.5) with MgT (*P* = 0.029) and 64.0 (52.0–79.0) with CBD + L-serine (*P* = 4.8 × 10⁻⁴). The remaining treatments had no significant effect (Fig. 3d). Maximum firing increased from 2.0 (1.6–3.0) in untreated neurons to 3.5 (2.3–5.8) with PS (*P* = 0.0041), 4.0 (3.0–4.0) with minocycline (*P* = 0.013), 3.5 (3.0–6.0) with CBD (*P* = 0.026) and 4.0 (3.0–5.0) with CBD + L-serine (*P* = 0.0027) (Fig. 3f). PS, minocycline, CBD and CBD + L-serine increased both measures of AP firing in this line, whereas L-serine and MgT increased only total firing.

Synaptic responses to treatment were more limited. In UOHi080, no single treatment changed EPSC frequency, whereas two combinations increased it from a median of 0.04 Hz (IQR 0.00–0.13) in untreated neurons: CBD + minocycline (0.33 Hz, 0.05–0.50; P = 0.0014) and CBD + L-serine (0.23 Hz, 0.01–0.56; P = 0.020) (Fig. 3i). No treatment changed EPSC amplitude in this line (Fig. 3k). In UOHi081, L-serine increased EPSC frequency from 0.22 Hz (0.08–0.37) in untreated neurons to 1.03 Hz (0.22–2.10; P = 0.0054) (Fig. 3j). LP reduced EPSC amplitude from 6.3 pA (5.0–8.4) to 4.6 pA (4.4– 6.0; P = 0.048) (Fig. 3l), even though amplitude in untreated UOHi081 neurons did not differ from controls. Overall, PS and CBD increased both total and maximum firing in both lines without changing EPSC frequency, whereas CBD + minocycline in UOHi080 and L-serine in UOHi081 increased both total firing and EPSC frequency.

### GRIN2B mutant cortical neurons exhibit transcriptional changes, with reduced synaptic gene expression in the line with the more severe synaptic deficit

To identify the transcriptional changes accompanying late-stage hypoexcitability and reduced synaptic activity, we performed RNA sequencing of untreated and treated neurons from both patient lines and of control neurons at the later stage, and first compared untreated *GRIN2B* mutant neurons with controls. At this stage the neurons from both lines fired fewer APs and had a lower EPSC frequency than control neurons (Fig. 3). Comparing untreated patient neurons with the pooled control lines at thresholds of adjusted P < 0.05 and |log₂FC| > 0.58, we identified 3,298 differentially expressed genes (DEGs) in UOHi080 (1,291 up, 2,007 down) and 1,991 in UOHi081 (739 up, 1,252 down) (Fig. 4a, b).

**Figure 4.**
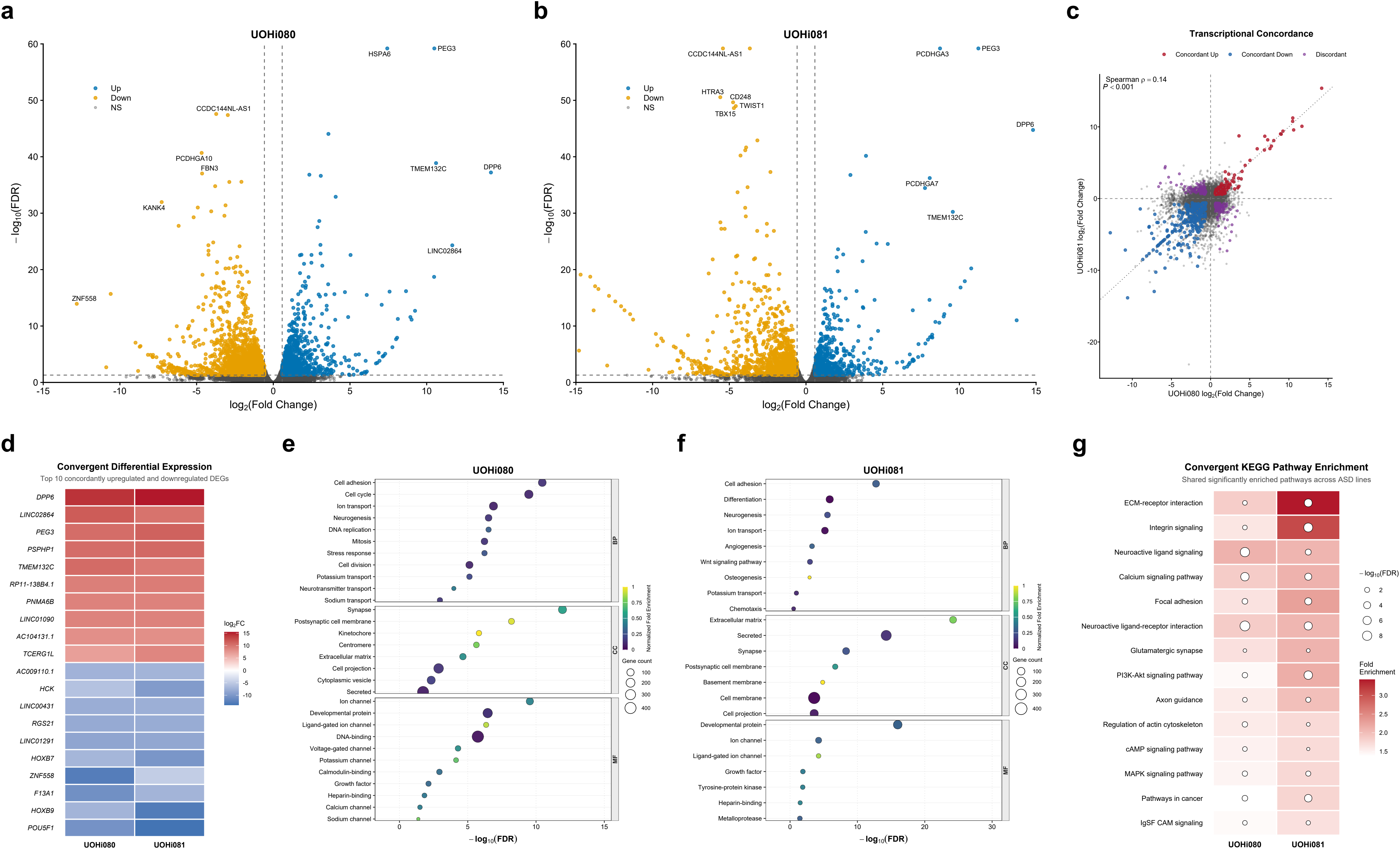
Ion channels and synapse-related pathways are dysregulated in *GRIN2B* mutant cortical neurons compared with healthy controls. Volcano plots of differentially expressed genes (DEGs) in untreated (a) UOHi080 and (b) UOHi081 neurons compared with control lines. Each point represents a gene, plotted by log₂ fold change against −log_10_ (FDR). Significantly upregulated genes are shown in blue, downregulated genes in orange, and non-significant genes in grey (FDR < 0.05 and |log₂FC| > 0.58; thresholds shown as dashed lines). The genes with the highest expression are labelled. (c) Transcriptional concordance between the two lines. Each point is a gene, plotted by its log₂ fold change in UOHi081 against that in UOHi080 (each vs control). Genes significantly changed in the same direction in both lines are shown as concordantly upregulated (red) or concordantly downregulated (blue). Genes changed in opposite directions are discordant (purple). The dotted line marks y = x. Spearman ρ = 0.14, *P* < 0.001. (d) Convergent differential expression between the two patient lines. The heatmap shows the ten most strongly concordant upregulated and the ten most strongly concordant downregulated DEGs shared by both lines, coloured by log₂ fold change relative to control. Functional enrichment of DEGs in (e) UOHi080 and (f) UOHi081 computed in DAVID using UniProt keywords, grouped into biological process (BP), cellular component (CC), and molecular function (MF). The x-axis shows −log_10_ (FDR). Dot size indicates the number of genes, and color indicates the normalized fold enrichment. (g) Convergent pathway enrichment. Pathways enriched in both lines at FDR < 0.05 are shown with dot size indicating −log_10_ (FDR) and color indicating fold enrichment. All enrichment analyses were performed in DAVID against its default background gene population.

To assess how much these transcriptional changes overlapped, we compared gene-level expression changes between UOHi080 and UOHi081. We observed a modest but significant positive correlation between the two lines across all 22,552 genes tested (Spearman ρ = 0.14, P < 0.001; Fig. 4c), indicating that a subset of genes changed in a similar direction despite overall heterogeneity between the lines. Of the 649 genes reaching significance in both lines, 447 changed in the same direction (141 up, 306 down) and 202 in opposite directions. The most strongly concordant genes included upregulated genes such as *DPP6*, *PEG3* and *TMEM132C*, and the downregulated genes such as *POU5F1, HOXB9* and *ZNF558* (Fig. 4d). Both lines carry *GRIN2B* variants yet share only a minority of their differentially expressed genes, suggesting that variants in the same gene may be associated with divergent transcriptional profiles. Because the two lines were derived from different donors, genetic background may also contribute to this divergence.

In both lines, DEGs were enriched for biological processes related to cell adhesion, neurogenesis, ion transport, and potassium transport; cellular components associated with synaptic and postsynaptic membrane components; and molecular functions involving ion channels (Fig. 4e, f). Shared enriched pathways included glutamatergic synapse, calcium signalling, neuroactive ligand–receptor interaction, ECM–receptor interaction, and focal adhesion (Fig. 4g). Beyond these shared categories, UOHi080 DEGs were enriched for genes associated with cell-cycle and voltage-gated ion channels, whereas UOHi081 DEGs were enriched for genes associated with angiogenesis, Wnt signalling, and basement membrane components (Fig. 4e, f). Extracellular matrix genes were enriched in both lines but far more strongly in UOHi081. Thus, despite largely distinct transcriptional profiles, both lines showed enrichment of pathways associated with cell adhesion, synaptic function, and ion transport at the hypoexcitable stage.

### Pharmacological treatments induce distinct, line-dependent transcriptional responses in *GRIN2B* mutant cortical neurons

To determine how pharmacological treatment altered gene expression, we sequenced cortical neurons from each ASD line treated with the drugs that showed the best improvements in the electrophysiological measurements: L-serine, minocycline, PS, or CBD at the later differentiation stage when the drugs rescue some of the phenotypes. Each treatment was compared with untreated neurons from the corresponding *GRIN2B* mutant neurons (Fig. 5). In UOHi080 neurons, each treatment produced a distinct transcriptional response (Fig. 5a–d). L-serine upregulated the expression of genes associated with cell division and DNA repair, such as *CENPF*, *KIF15* and *POLQ*, while reducing the extracellular matrix associated genes, including *LOXL4* and *TGFBI* (Fig. 5a). Minocycline predominantly induced interferon-responsive genes, including *IFIT1*, *IFI44* and *SAMD9*, alongside reduced expression of *LRATD1* and *PER2* (Fig. 5b). PS upregulated *H19*, *EMILIN1* and *SST* expression while decreasing *LRATD1* and *VCAM1* (Fig. 5c). CBD treatment increased the expression of *DCT* and *PTGDS* and reduced *IGFBPL1* and *SERPINE1* (Fig. 5d).

**Figure 5.**
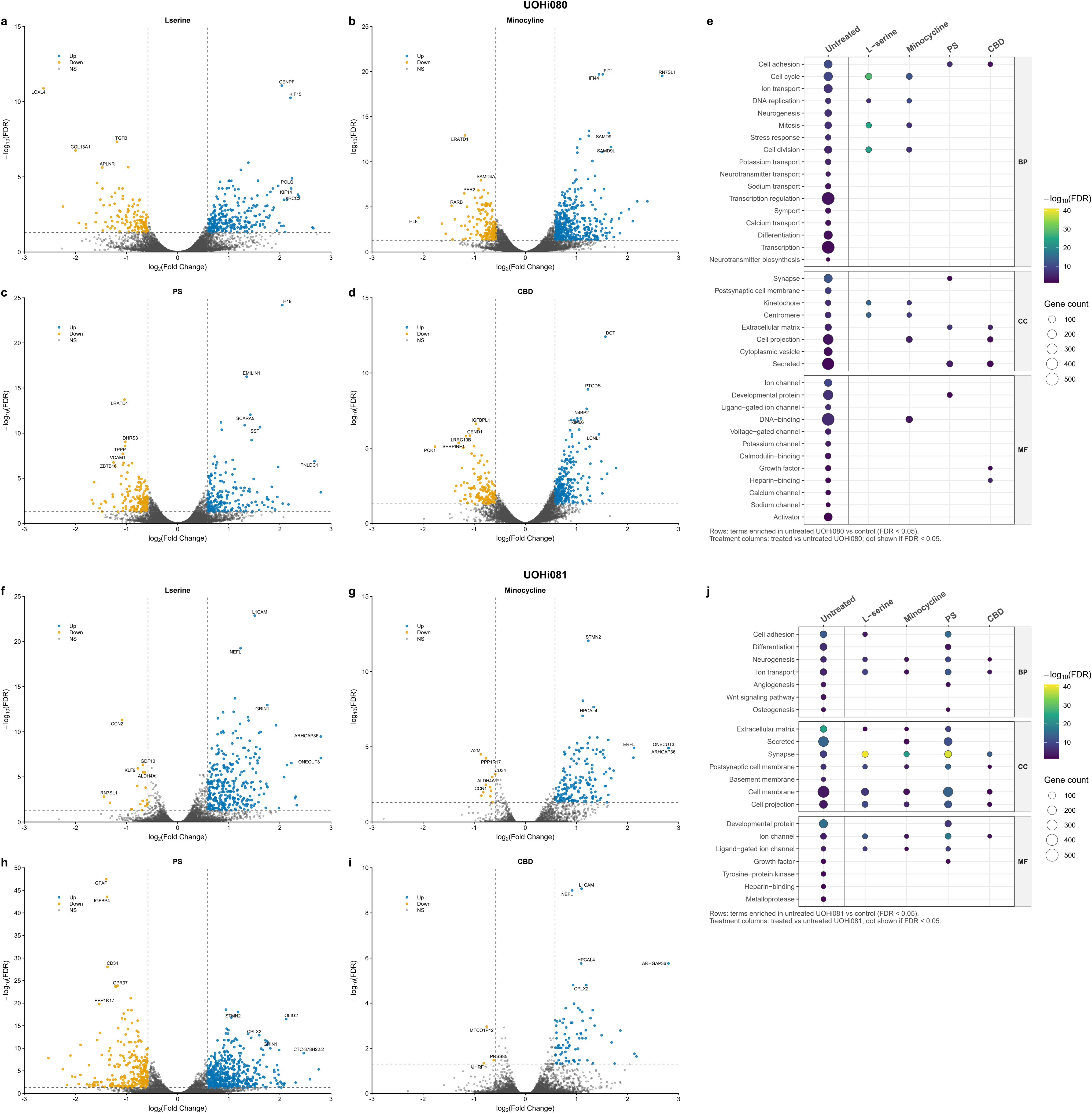
L-serine, PS, and CBD treatment alter the transcriptome of GRIN2B patient-derived neurons in a line-specific manner. Differentially expressed genes (volcano plots) and enriched functional terms (dot plots) in UOHi080 and UOHi081 neurons treated with L-serine, minocycline, PS, or CBD, each compared with untreated neurons of the same line. UOHi080: Volcano plots of differentially expressed genes for (a) L-serine, (b) Minocycline, (c) PS, and (d) CBD compared to untreated neurons are presented for UOHi080 cortical neurons. (e) Functional terms enriched in untreated neurons compared with control (column 1) and the related changes after treatment with L-serine (column 2), minocycline (column 3), PS (column 4), and CBD (column 5). Similarly, analysis for UOHi081: Volcano plots of differentially expressed genes for (f) L-serine. (g) Minocycline. (h) PS. (i) CBD. (j) Functional terms enriched in untreated neurons compared with control (column 1) and the related changes after treatment with L-serine (column 2), minocycline (column 3), PS (column 4), and CBD (column 5). Volcano plots: upregulated genes are blue, downregulated genes are orange, and non-significant genes are grey (FDR < 0.05, |log₂FC| > 0.58; thresholds shown by dashed lines). The five most significant genes in each direction are labelled; y-axis scales differ between panels. Dot plots: terms are grouped as BP, CC, and MF. Dots indicate significant enrichment (FDR < 0.05); colour shows −log_10_ (FDR) and size shows the number of genes, on scales shared between e and j. BP: Biological process; CC: Cellular component; MF: Molecular function; PS: Pregnenolone sulfate; CBD: Cannabidiol; FC: Fold change; FDR: False discovery rate

These transcriptional responses involved different subsets of the functional categories enriched in untreated UOHi080 neurons (Fig. 5e, Supplementary Fig. 1). L-serine and minocycline primarily affected genes associated with cell-cycle regulation, DNA replication, mitosis, cell division, kinetochores, and centromeres, while minocycline additionally affected genes associated with cell projection and DNA-binding genes. In contrast, PS and CBD predominantly affected genes associated with cell adhesion, extracellular matrix, and secreted-protein categories. PS also affected genes involved in synaptic function and development, whereas CBD altered genes associated with growth-factor and heparin binding. Despite these transcriptional changes, none of the treatments produced significant enrichment of ion-transport or ion-channel categories, even though PS and CBD significantly increased neuronal firing in UOHi080 (Fig. 3c). Both compounds act directly on receptor and channel function, and firing can be altered by one or two conductances that category-level enrichment would not detect, so an ion-channel transcriptional signature was not required for the effect.

UOHi081 neurons exhibited a different pattern, characterized by treatment-associated increases in several neuronal and synaptic genes (Fig. 5f–i). L-serine resulted in upregulation of *L1CAM*, *NEFL* and *GRIN1* and downregulation of *CCN2* and *GDF10* (Fig. 5f). Minocycline upregulated *STMN2* and *HPCAL4* and reduced *A2M* and *CD34* (Fig. 5g). PS produced the broadest response, upregulating *STMN2*, *CPLX2* and *GRIN1* and downregulating *GFAP*, *IGFBP4* and *CD34* (Fig. 5h). In contrast, CBD altered few genes, mainly upregulating *L1CAM*, *NEFL* and *CPLX2* (Fig. 5i). Several neuronal genes were therefore shared across treatments. Genes typical of non-neuronal cells, such as *GFAP* and *CD34*, were downregulated.

Functional-category analysis further distinguished UOHi081 from UOHi080 (Fig. 5j, Supplementary Fig. 2). All four treatments affected genes within synaptic, postsynaptic membrane, cell projection, ion-transport, neurogenesis, and ion-channel categories enriched in untreated UOHi081 neurons. These molecular changes occurred alongside increased neuronal firing across all four treatment groups (Fig. 3d). Synaptic-category enrichment was particularly pronounced following L-serine and PS treatment. However, L-serine was the only treatment associated with a significant increase in EPSC frequency (Fig. 3j). PS additionally affected a broad range of categories involving cell adhesion, neuronal differentiation, extracellular matrix, and developmental processes. In contrast, CBD showed the most restricted transcriptional response.

Overall, the two *GRIN2B* mutant lines showed distinct transcriptional responses to the same pharmacological interventions. Treatment-associated changes in UOHi080 predominantly involved cell-cycle and extracellular-matrix-related processes, whereas UOHi081 showed greater involvement of neuronal and synaptic categories, accompanied by changes in electrophysiological activity.

### Treatment produces a shift of the disease-associated transcriptome towards control

We next asked whether the treatments moved patient neurons towards a control-like state (Fig. 6a). In both lines, every treatment reversed a larger fraction of disease-associated DEGs than expected from expression-matched random gene sets (null range 54–69%), ranging from 63.2% (CBD) to 80.1% (minocycline) in UOHi080 and from 60.0% (PS) to 71.3% (L-serine) in UOHi081 (permutation P < 0.0001 in all cases except PS in UOHi081, P = 0.0059; Fig. 6a). The excess over the null was small, between 0.6 percentage points (PS in UOHi081) and 11.2 percentage points (minocycline in UOHi080). Only a minority of these shifts reached significance for individual genes (Fig. 6b). Genes that moved significantly towards control accounted for 4.6–13.4% of disease-associated DEGs in UOHi080 and 1.3–11.6% in UOHi081, whereas up to 5.7% moved significantly further from control, the largest such fraction occurring with PS in UOHi081.

**Figure 6.**
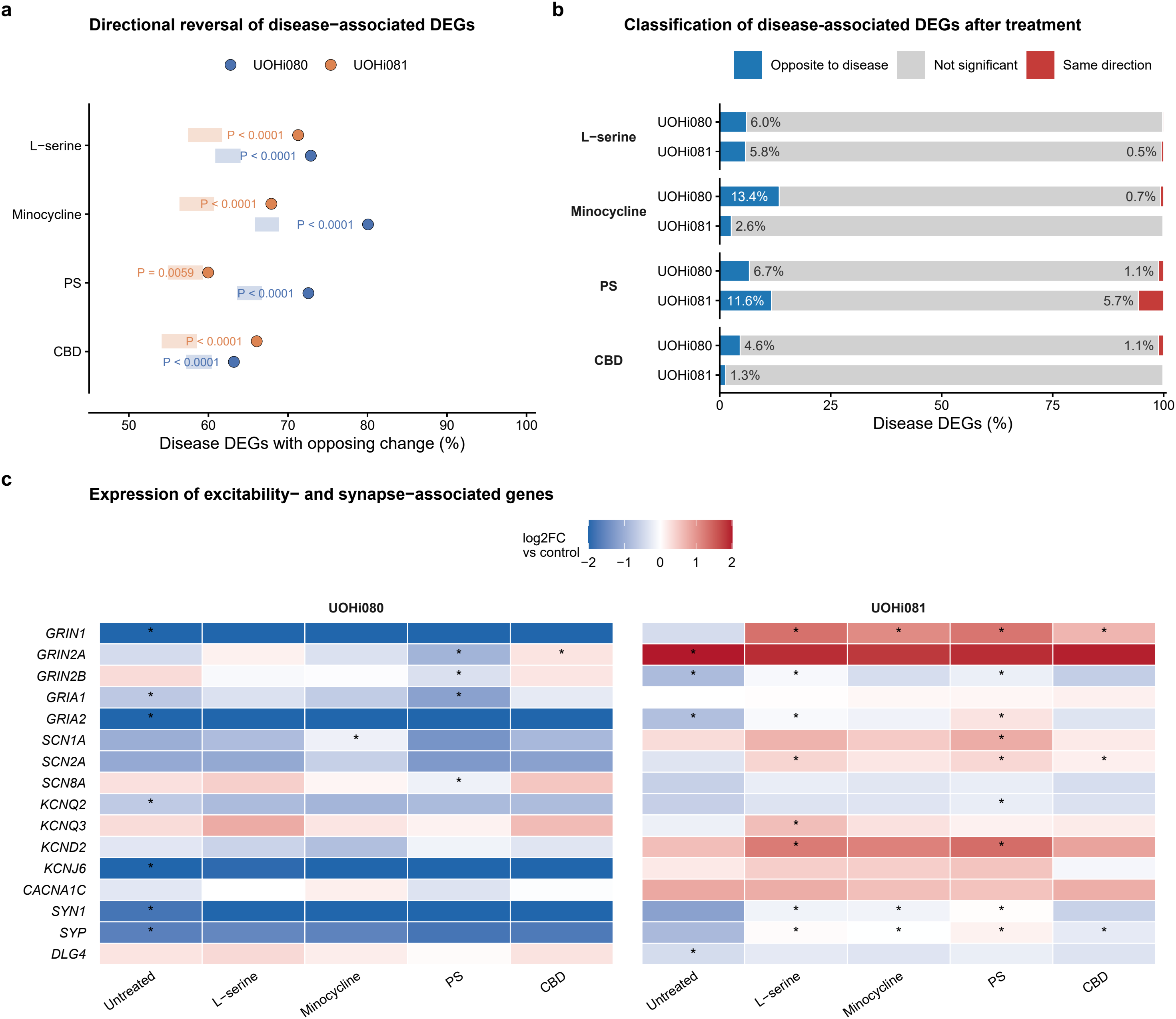
Treatments partially reverse the disease transcriptome and restore GRIN2B and synaptic gene expression in UOHi081. Effect of treatment on disease-associated DEGs, defined as genes differentially expressed between untreated patient neurons and the two control lines (BH-adjusted P < 0.05, |log₂FC| > 0.58). (a) Percentage of disease-associated DEGs shifted in the direction opposite to the disease effect by each treatment, counted by direction alone, regardless of significance. UOHi080 is blue, and UOHi081 is orange. Shaded bars show the 95% range from expression-matched random gene sets of the same size, drawn separately for each line (10,000 permutations). *P* values are one-sided empirical permutation *P* values. (b) Fate of disease-associated DEGs after treatment. Each gene was classified as opposing (significant treatment-associated change opposite to the disease effect), same direction (significant treatment-associated change in the same direction as the disease effect), or not significant, using BH-adjusted P < 0.05. Numbers show the percentage of opposing genes on the left and same-direction genes on the right. (c) Expression of 16 selected genes involved in glutamatergic transmission (GRIN1, GRIN2A, GRIN2B, GRIA1, GRIA2), intrinsic excitability (SCN1A, SCN2A, SCN8A, KCNQ2, KCNQ3, KCND2, KCNJ6, CACNA1C) and synaptic structure (SYN1, SYP, DLG4). Colour shows log₂FC compared with control (white, control level; scale capped at ±2). Stars mark BH-adjusted P < 0.05: compared with control for untreated neurons, and compared with untreated neurons for treated neurons. RNA sequencing was performed at week 9 of differentiation (two libraries per condition from a single differentiation). DEG: Differentially expressed gene; FC: Fold change; BH: Benjamini–Hochberg; PS: Pregnenolone sulfate; CBD: Cannabidiol.

Activity-related genes responded differently in the two lines (Fig. 6c). In untreated UOHi080 neurons, which showed the more severe synaptic deficit (Fig. 3i, k), genes encoding glutamate receptor subunits (*GRIN1, GRIA1, GRIA2*), presynaptic proteins (*SYN1, SYP*), and the potassium channels *KCNJ6* and *KCNQ2* were downregulated. Of these, only PS produced a significant change, reducing *GRIA1* further below control, while the remaining genes were unaltered by any treatment.

This persistence coincided with the absence of any effect of the four sequenced treatments on EPSC frequency or amplitude in this line (Fig. 3i, k).

In untreated UOHi081 neurons, *GRIN2A* expression was increased relative to controls and was not significantly altered by any of the four treatments. In contrast, *GRIN2B* and *GRIA2* were downregulated, and L-serine and PS significantly increased both relative to untreated neurons. DLG4 was also reduced in untreated neurons and was not altered by any treatment. Treatment-associated increases were observed in synaptic genes, with *SYN1* upregulated by L-serine, minocycline, and PS, and SYP by all four treatments. GRIN1 expression was increased following all four treatments. Several ion channel transcripts also increased: KCND2 with L-serine and PS, SCN2A with L-serine, PS, and CBD, KCNQ3 with L-serine, and SCN1A and KCNQ2 with PS (Fig. 6c). Of the genes that responded to treatment, only GRIN2B and GRIA2 differed significantly from control in untreated neurons.

The extent of transcriptional reversal did not match the functional response. In UOHi080, minocycline produced the largest reversal, shifting 80.1% of disease-associated DEGs toward control (13.4% significantly; Fig. 6a, b) but did not significantly increase total firing (median 52.5, IQR 40.2– 68.2, versus 38.0, 21.9–51.3, in untreated neurons; *P* = 0.12; Fig. 3c). By contrast, PS increased total firing (median 84.0, IQR 54.0–104.0; *P* = 6.4 × 10⁻⁴; Fig. 3c) with a smaller reversal (72.6%; 6.7% significantly; Fig. 6a, b). In UOHi081, L-serine, the only treatment that increased EPSC frequency (Fig. 3j), produced the largest reversal (71.3%; 5.8% significantly; Fig. 6a, b). CBD, which produced the largest increase in total firing (median 71.0, IQR 49.0–103.5, versus 37.0, 9.6–47.4, in untreated neurons; Fig. 3d), reversed fewer genes (66.1%; 1.3% significantly; Fig. 6a, b). Each treatment therefore shifted part of the disease-associated transcriptional change toward control, but the extent of this shift did not match its effect on firing or synaptic activity.

## Discussion

In this study, we followed iPSC-derived cortical neurons from two individuals carrying predicted loss-of-function *GRIN2B* variants through maturation. We tested a panel of candidate compounds against the resulting phenotypes. Both lines displayed a similar developmental pattern of intrinsic excitability. At five weeks of differentiation, neurons from both lines fired more APs than controls, whereas by nine weeks both showed reduced firing and impaired excitatory synaptic activity. However, the developmental patterns of excitatory synaptic transmission differed between the lines. In UOHi081, EPSC frequency remained relatively stable between five and nine weeks, whereas control neurons showed an increase. In UOHi080, EPSC frequency did not differ significantly from controls at five weeks but was markedly lower at week nine.

Similar developmental changes in excitability have been reported in other ASD-associated neuronal models. A transition from early hyperexcitability to later hypoexcitability has been observed in IQSEC2-mutant hippocampal neurons (73) and, more recently, in *KAT6A*-mutant cortical neurons (74). Early maturation and hyperexcitability have also been described in cortical neurons carrying several other ASD-associated variants (32). These observations suggest that maturation-dependent changes in excitability are not restricted to a single gene. However, findings across other genetic models are not always consistent. Human iPSC-derived neurons with a homozygous TSC2 mutation showed reduced excitability (75), whereas biallelic TSC2 iPSC-derived neurons showed hyperactivity, with hypersynchrony in both biallelic and heterozygous lines (76). Differences in genotype, genetic background, experimental conditions, and maturation stage may contribute to these contrasting findings. Together, these studies highlight the importance of assessing neuronal function at multiple stages of differentiation, as measurements at a single time point may not capture the progression of electrophysiological abnormalities.

The mechanisms underlying these later-stage electrophysiological abnormalities remain unclear. One potential contributor is DPP6, the most strongly upregulated gene shared by both lines (Fig. 4d). DPP6 encodes DPPX, an auxiliary subunit of Kv4-containing A-type potassium channels that regulates their surface expression and function(77). Increased Kv4-mediated A-type current could restrain repetitive firing. The shared upregulation of *DPP6* may therefore provide a molecular link to the reduced neuronal excitability despite their different *GRIN2B* variants. However, whether *DPP6* upregulation alters potassium-channel function in these neurons remains to be determined.

Given the role of GluN2B-containing NMDA receptors in neuronal maturation and synaptic plasticity, reduced *GRIN2B* function may contribute to abnormalities in excitatory synaptic development(18). These effects may extend beyond NMDA receptor function to other components of synaptic transmission (24, 26, 27). Consistent with this possibility, the two *GRIN2B* lines showed distinct patterns of synaptic gene expression and electrophysiological abnormalities. In UOHi080, reduced expression of *GRIN1, GRIA1, GRIA2, SYN1*, and SYP was accompanied by decreases in both EPSC frequency and amplitude. Downregulation of the presynaptic genes *SYN1* and *SYP* may reflect alterations in synaptic vesicle regulation or presynaptic function, potentially contributing to the reduced EPSC frequency. Similarly, reduced expression of the AMPA receptor subunits *GRIA1* and *GRIA2* is consistent with the smaller EPSC amplitudes, although the underlying changes in receptor abundance or function were not directly assessed. In contrast, *GRIN1* is unlikely to contribute substantially to the recorded EPSCs, as NMDA receptor-mediated currents are largely suppressed by magnesium block at the holding potential of −60 mV. UOHi081 showed a different pattern of synaptic gene dysregulation, involving *GRIN2B* and *GRIA2*, accompanied by reduced EPSC frequency but unchanged amplitude. Previous studies have shown that reduced GluN2B function can impair dendritic growth during an early developmental window (25, 78). Such an early impairment could limit subsequent synapse formation, potentially explaining why EPSC frequency in UOHi081 remained relatively stable between the early and late differentiation stages, whereas it increased in control neurons. Whether impaired dendritic development or synapse formation contributes to this pattern remains to be determined.

Having identified abnormalities in neuronal excitability and excitatory synaptic transmission, we next examined whether these deficits could be improved by pharmacological treatment. We evaluated nine treatment conditions per line, eleven in total, with seven shared between the lines, and compared AP firing and EPSCs in treated and untreated neurons at both maturation stages. D-serine, L-serine, MgT, and PS were selected for their effects on glutamatergic signaling and synaptic plasticity, which are directly relevant to the predicted loss of GluN2B function. Minocycline, luteolin, nabumetone, LP, and CBD were selected for their reported effects on inflammatory, glial, and stress-related pathways implicated in ASD. Two combinations, CBD with minocycline and CBD with L-serine, were added based on preliminary responses in these lines.

The compounds produced different effects at the two differentiation stages. At five weeks, when both lines fired above control, the significant effects were primarily reductions in maximum evoked firing in UOHi081 and EPSC amplitude in UOHi080. At nine weeks, when firing and EPSC frequency had fallen below control, several treatments increased neuronal activity towards control levels. PS and CBD increased evoked firing in both lines and are therefore particularly promising candidates for further investigation across different *GRIN2B* variants. D-serine improved firing in UOHi080, and L-serine and MgT in UOHi081. The synaptic deficit showed more limited improvement and responded differently in each line, to L-serine in UOHi081 and to the two CBD combinations in UOHi080. LP reduced EPSC amplitude in UOHi081, suggesting an unfavourable effect on this electrophysiological parameter.

Treatment-induced transcriptional responses differed markedly between the two *GRIN2B* mutant lines, reflecting the heterogeneity observed at baseline. In UOHi081, L-serine and PS each increased the expression of *GRIN1, GRIA2, SYN1, SYP*, and *GRIN2B* toward control levels, while minocycline increased GRIN1, SYN1, and SYP, with the magnitude and statistical significance varying across genes and treatments. In contrast, UOHi080 showed no significant increase in these genes following any treatment, while PS further reduced *GRIA1* and *GRIN2B* expression. The similar transcriptional responses to three pharmacologically distinct compounds in UOHi081, but not UOHi080, suggest that treatment responsiveness may be influenced by line-specific biological characteristics as well as the compound administered. Clinical evidence supports the importance of variant class in GRIN-related disorders (45). Both lines here carry predicted loss-of-function variants, yet their responses differed.

The relationship between transcriptional changes and functional improvement was particularly evident following L-serine treatment. In UOHi081, L-serine was the only single compound to increase EPSC frequency and was also among the treatments producing the largest changes in synaptic gene expression. These findings suggest that the functional improvement may be associated with changes in synaptic gene expression, although a direct mechanistic relationship remains to be established. Previous clinical studies, including a retrospective series and a single-arm phase 2A trial, have reported improvements in clinical or electrophysiological outcomes following L-serine treatment in individuals with *GRIN2B*-related disorders, further supporting its potential therapeutic relevance (47, 48). In UOHi080, L-serine alone did not significantly improve EPSC frequency, and the synaptic deficit in that line responded only to cannabidiol-containing combinations. In UOHi080, the synaptic deficit responded only to cannabidiol-containing combinations, not to L-serine or any other single compound.

Overall, our findings support targeted pharmacological approaches to the neuronal dysfunction associated with GRIN2B variants, and point to several candidates. PS and CBD improved AP firing in both *GRIN2B*-mutant lines and should be prioritized for late-stage hypoexcitability. L-serine is the strongest candidate for excitatory synaptic function, having increased AP firing and EPSC frequency in UOHi081 alongside increased expression of synaptic genes. In UOHi080, where no single compound improved EPSC frequency, CBD combined with L-serine or minocycline did so, which makes combinations worth examining where single compounds fail. These candidates require testing in additional patient-derived lines, selected on functional response, to establish the reproducibility of their effects and their therapeutic relevance for *GRIN2B*-related disorders.

## Authors contribution

WAR performed cell culture, RNA isolation, immunocytochemistry, data analysis, figures and illustrations, and wrote the manuscript. OS performed patch-clamp and data analysis. AS performed patch-clamp and data analysis. AC assisted in cell culture. YH assisted in cell culture. RN assisted in cell culture. UT helped with patch-clamp. OP assisted in cell culture. MTR assisted in calcium imaging. SS designed and supervised all experimental work, reviewed, and edited the manuscript. All authors approved the final version of the manuscript.

## Supporting information

Supplementary figure S1 Quantification for staining

Supplementary Figure S2_GO_All_Treatments_Individual_plots_UHOi080

Supplementary Figure S3_GO_All_Treatments_Individual_Plots_UHOi081

## Acknowledgments

The authors acknowledge support from 2Bcured, the Israel Science Foundation (ISF grants 1994/21 and 3252/21), and the Zuckerman STEM Leadership Program, awarded to S.S. We are also grateful to the individuals and families who contributed samples to this study.

