## Supplementary figure S1 Quantification for staining for "Pregnenolone sulfate, cannabidiol, minocycline, and L-serine differentially improve neuronal function in patient-derived cortical neurons carrying *GRIN2B* variants"

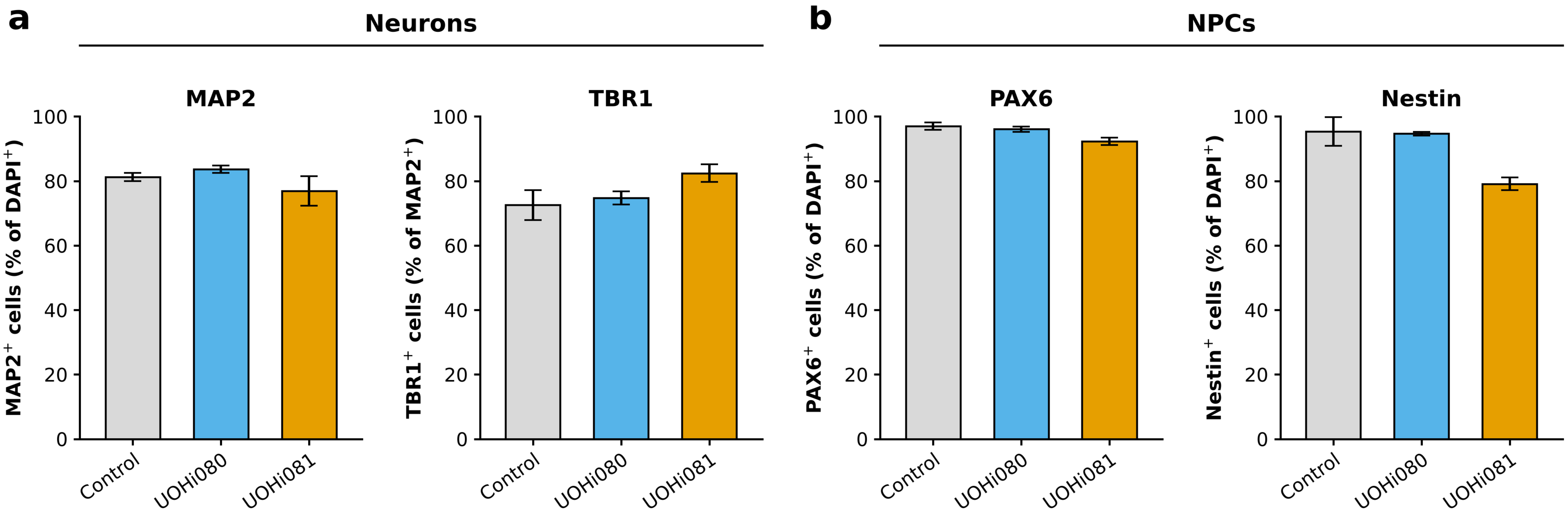


**Supplementary Figure 1, Quantification of neuronal and neural progenitor markers.**

(a) Neurons at week 9: percentage of $DAPI^+$ cells that were $MAP2^+$ (left) and percentage of $MAP2^+$ neurons that were $TBR1^+$ (right). (b) NPCs: percentage of $DAPI^+$ cells that were $PAX6^+$ (left) and $Nestin^+$ (right). Cells were counted automatically from raw single-channel images. We segmented nuclei from the DAPI channel and classified each cell using fixed criteria applied identically to all images: $TBR1^+$ and $PAX6^+$ when nuclear intensity was ≥1.6-fold above the local background, and $MAP2^+$ and $Nestin^+$ when perinuclear intensity exceeded background by a fixed threshold. Bars show mean ± SEM of fields (≈655 × 655 µm each): n = 3 per line for neurons (3,177–3,876 nuclei per line); n = 4 (control, UOHi081) or 3 (UOHi080) for NPCs.
