## Supplementary figures and images for "Pregnenolone sulfate, cannabidiol, minocycline, and L-serine differentially improve neuronal function in patient-derived cortical neurons carrying *GRIN2B* variants"

### Supplementary Figure S2_GO_All_Treatments_Individual_plots_UHOi080

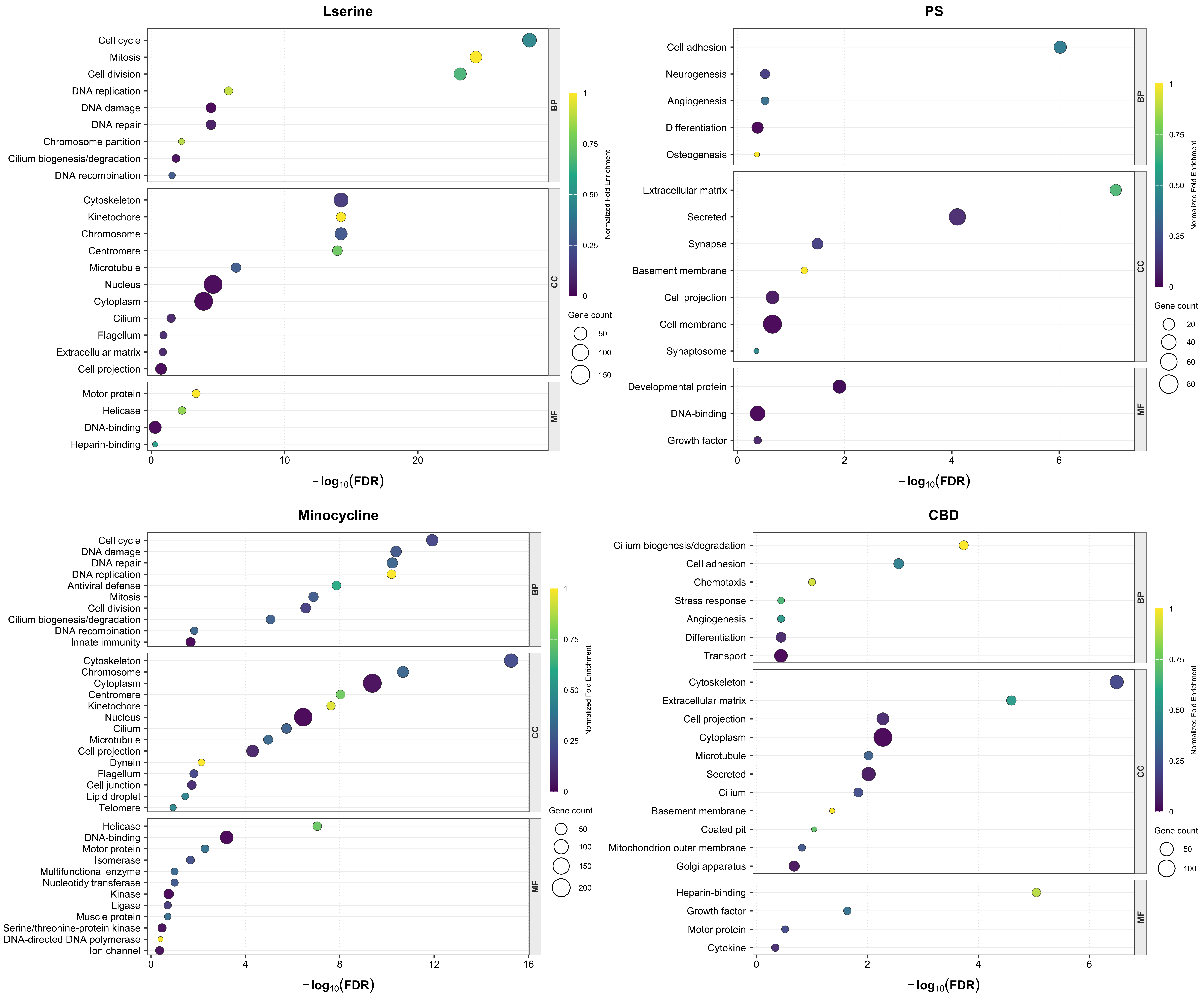

Lserine
Cell cycle
Mitosis
Cell division
DNA replication
DNA damage
DNA repair
Chromosome partition
Cilium biogenesis/degradation
DNA recombination
BP
Cytoskeleton
Kinetochore
Chromosome
Centromere
Microtubule
Nucleus
Cytoplasm
Cilium
Flagellum
Extracellular matrix
Cell projection
CC
Motor protein
Helicase
DNA-binding
Heparin-binding
MF
0 10 20
$-\log_{10}(FDR)$
1
0.75
0.50
0.25
0
Normalized Fold Enrichment
Gene count
50
100
150

PS
Cell adhesion
Neurogenesis
Angiogenesis
Differentiation
Osteogenesis
BP
Extracellular matrix
Secreted
Synapse
Basement membrane
Cell projection
Cell membrane
Synaptosome
CC
Developmental protein
DNA-binding
Growth factor
MF
0 2 4 6
$-\log_{10}(FDR)$
1
0.75
0.50
0.25
0
Normalized Fold Enrichment
Gene count
20
40
60
80

Minocycline
Cell cycle
DNA damage
DNA repair
DNA replication
Antiviral defense
Mitosis
Cell division
Cilium biogenesis/degradation
DNA recombination
Innate immunity
BP
Cytoskeleton
Chromosome
Cytoplasm
Centromere
Kinetochore
Nucleus
Cilium
Microtubule
Cell projection
Dynein
Flagellum
Cell junction
Lipid droplet
Telomere
CC
Helicase
DNA-binding
Motor protein
Isomerase
Multifunctional enzyme
Nucleotidyltransferase
Kinase
Ligase
Muscle protein
Serine/threonine-protein kinase
DNA-directed DNA polymerase
Ion channel
MF
0 4 8 12 16
$-\log_{10}(FDR)$
1
0.75
0.50
0.25
0
Normalized Fold Enrichment
Gene count
50
100
150
200

CBD
Cilium biogenesis/degradation
Cell adhesion
Chemotaxis
Stress response
Angiogenesis
Differentiation
Transport
BP
Cytoskeleton
Extracellular matrix
Cell projection
Cytoplasm
Microtubule
Secreted
Cilium
Basement membrane
Coated pit
Mitochondrion outer membrane
Golgi apparatus
CC
Heparin-binding
Growth factor
Motor protein
Cytokine
MF
0 2 4 6
$-\log_{10}(FDR)$
1
0.75
0.50
0.25
0
Normalized Fold Enrichment
Gene count
50
100
