## Supplementary Figure S3_GO_All_Treatments_Individual_Plots_UHOi081 for "Pregnenolone sulfate, cannabidiol, minocycline, and L-serine differentially improve neuronal function in patient-derived cortical neurons carrying *GRIN2B* variants"

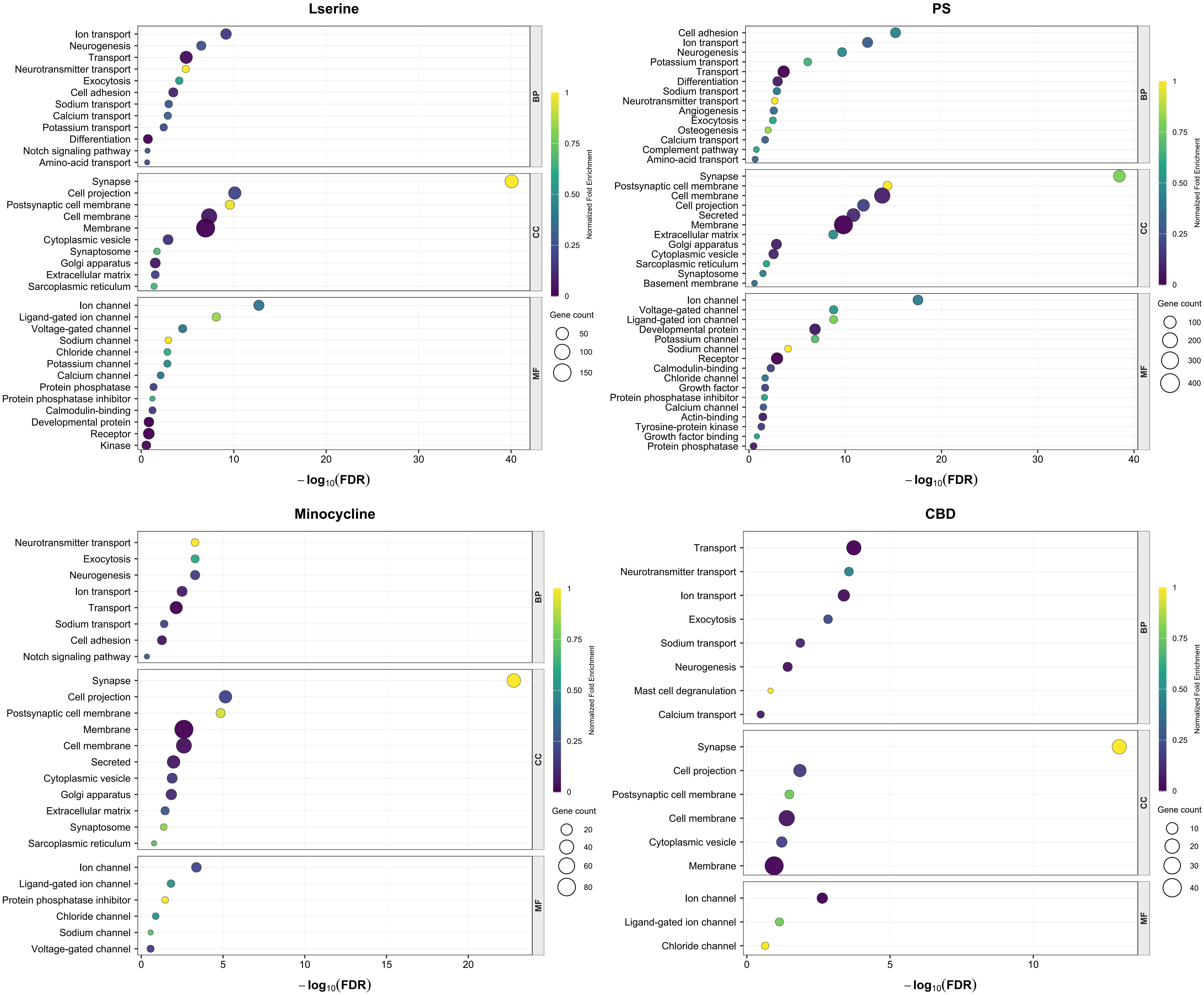


**Supplementary Figure S3. Functional enrichment of genes altered by each treatment in UOHi081 neurons.**
Enrichment analysis of DEGs in UOHi081-derived neurons treated with (a) L-serine, (b) PS, (c) minocycline, or (d) CBD, compared with untreated neurons. Terms are grouped into biological process (BP), cellular component (CC), and molecular function (MF) categories. The x-axis shows enrichment significance as $-\log_{10}(FDR)$. Dot size shows the number of genes per term, and dot colour shows fold enrichment normalised to 0–1 within each treatment. Enrichment was performed with DAVID; terms with $FDR < 0.05$. PS: Pregnenolone sulfate; CBD: Cannabidiol.
